# Phylogenomics, Comparative Morphology, and Divergence Dating of the Dragonfly Genus *Erpetogomphus* Selys, 1858 (Odonata: Gomphidae)

**DOI:** 10.64898/2026.12.15.774279

**Authors:** Zack Stack, Violet Onsongo, Ellie Gamett, Fope Akanni, Avery Pennington, John Abbott, Seth Bybee, Paul B. Frandsen, Robert Guralnick, Jessica Ware

## Abstract

The genus *Erpetogomphus* Selys, 1858, comprises a distinctive group of 24 extant species of clubtail dragonflies (Odonata: Gomphidae) commonly referred to as ringtails, which are distributed across North and Central America and into northern South America. Despite detailed morphological classification, to date comprehensive molecular phylogenetic analyses of *Erpetogomphus* are lacking, limiting our understanding of their evolutionary relationships and the timing of their diversification. To address this knowledge gap, we generated genomic data from museum specimens using Anchored Hybrid Enrichment (AHE), reconstructed phylogenetic relationships through concatenated maximum-likelihood and multispecies coalescent approaches, and estimated divergence times calibrated with the Miocene amber fossil *E. shii*. We also examined male secondary genitalic characters. Our study represents the most comprehensive molecular phylogenetic study of the genus *Erpetogomphus* to date, encompassing 15 out of 24 species, representing 63% of the genus. Our analyses recovered *Erpetogomphus* as monophyletic with three distinct evolutionary lineages (crotalinus, ophibolus, and eutainia) that match the groups Garrison (1994) identified from morphology and are further supported by comparative morphological differences in secondary male genitalia. Our dated phylogeny places the origin of crown *Erpetogomphus* at ∼12.5 Ma, with most divergences among living species occurring from the latest Miocene through the Pliocene (∼5.3–2.6 Ma). These findings provide a molecular and temporal framework for reassessing species relationships, predicting the placement of unsampled species, and tracing the evolution of morphological synapomorphies within *Erpetogomphus,* while contributing to broader efforts to resolve phylogenetic relationships and refine systematic classification of Gomphidae.

## Introduction

Species of *Erpetogomphus* are small- to medium-sized clubtail dragonflies in the family Gomphidae, commonly called ringtails. They are easily recognized by prominent pale rings on the middle abdominal segments and a green thorax, often marked with dark stripes (Garrison, 1994). In many species, including *E. constrictor, E. ophibolus, E. sabaleticus, E. boa, E. lampropeltis* and *E. eutainia*, the thorax and face are blue-green, a coloration unique to *Erpetogomphus* among Gomphidae (Abbott, 2015). The terminal abdominal segments in males are club shaped, characteristic of Gomphidae, and are usually orange or brown (Fig. 1). A defining synapomorphy of the genus is the presence of dorsally curved, non-divergent epiprocts in males (Garrison, 1994).

**Figure 1.**
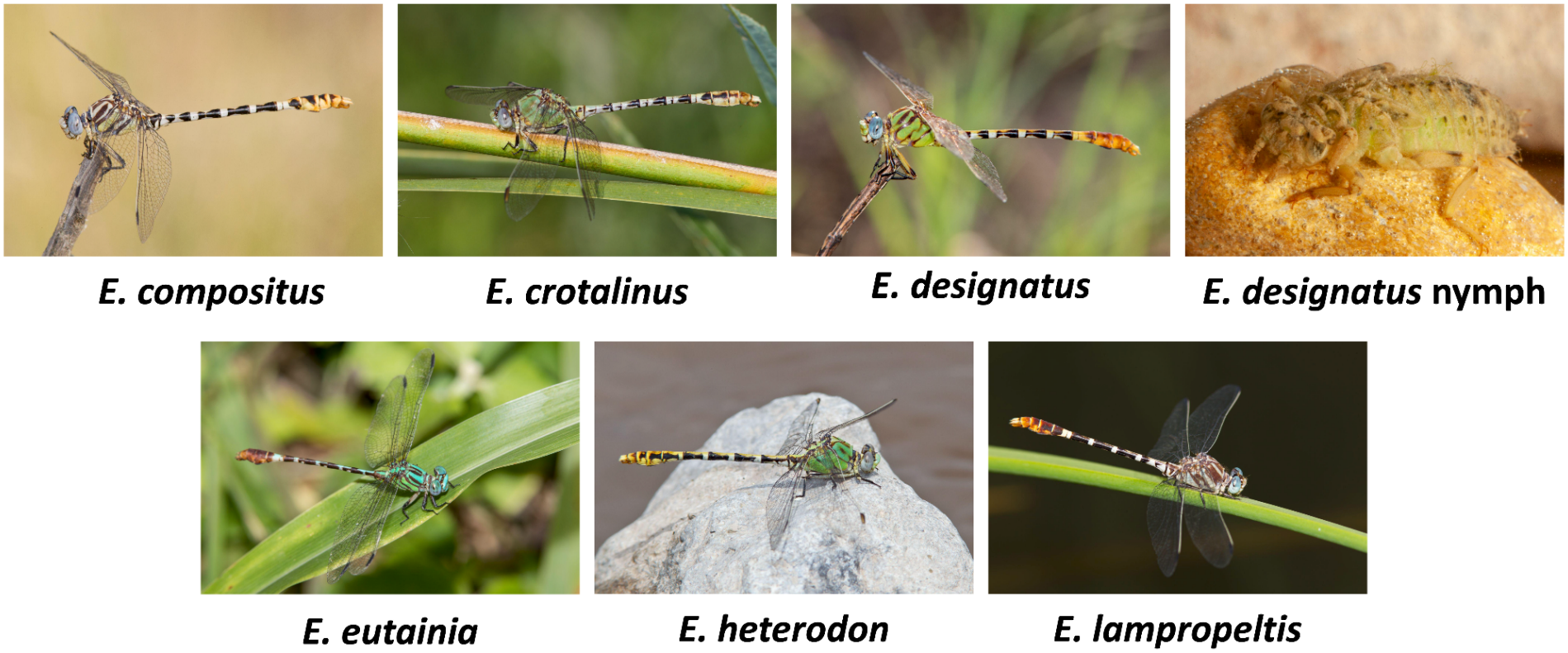
Adults of six species of Erpetogomphus and an E. designatus nymph. Photo credits: John Abbott (E. eutainia, E. designatus, E. designatus nymph) and Greg Lasley (E. compositus, E. crotalinus, E. heterodon, E. lampropeltis).

With a total of 24 extant species known (Paulson et al., 2025), *Erpetogomphus* is distributed across North and Central America with the highest species richness in southern Mexico, extending south to northern Colombia and Venezuela (Garrison et al., 2006). Adults are typically observed flying along streams and rivers, a behavior consistent with many other Gomphidae (Garrison, 1994; Letsch et al., 2016). Within that range, species use a variety of lotic habitats. *E. designatus* occurs along clear sandy or rocky streams and rivers with moderate current, while *E. eutainia* favors small- to medium-sized streams with moderate to swift currents and sandy or cobble substrates (Abbott, 2015). *E. heterodon* and *E. lampropeltis* are found in shallow, swift rivers with rocky or cobble bottoms, including open desert streams, and *E. compositus* and *E. crotalinus* occur along sandy or rocky desert streams, creeks, and irrigation ditches (Abbott, 2015). Nymphs are also lotic but are usually found where the current is slow (Novelo-Gutiérrez, 2002a). Some live among stones and rough gravel in shallow streams and rivers, including *E. crotalinus* and *E. lampropeltis* (Novelo-Gutiérrez, 2002a) and *E. bothrops, E. elaps and E. eutainia*, which occur together in the same rivers (Novelo-Gutiérrez, 2005). Others live in finer sediment along stream margins. *E. liopeltis* and *E. viperinus* occupy sand banks (Novelo-Gutiérrez, 2005), and *E. agkistrodon*, *E. erici*, *E. ophibolus*, *E. boa*, and *E. cophias* occur in sandy or muddy banks, often with decaying leaves, in shaded or slow-flowing stretches of rocky streams (Novelo-Gutiérrez, 2002a, 2002b).

*Erpetogomphus* was revised by Garrison based on morphological data, which included a comprehensive dichotomous key for the genus and a cladogram of 21 species based on 41 morphological characters (1994). In this analysis, Garrison identified three distinct groups within the genus: the “ophibolus group,” containing *E. tristani*, *E. sabaleticus*, *E. constrictor*, *E. ophibolus*, *E. schausi*, and *E. agkistrodon*; the “eutainia group,” containing *E. leptophis* and *E. eutainia*; and the “crotalinus group,” which was further divided into two subgroups: the “elaps subgroup,” containing *E. elaps*, *E. elaphe*, *E. liopeltis*, *E. bothrops*, and *E. viperinus*; and the “crotalinus subgroup,” containing *E. designatus*, *E. sipedon*, *E. lampropeltis*, *E. crotalinus*, *E. heterodon*, *E. compositus*, *E. boa*, and *E. cophias*.

Since this revision, four additional *Erpetogomphus* species have been described, three extant and one extinct. *E. erici* was described in 1999 based on specimens collected in Veracruz, Mexico (Novelo-Gutiérrez & Garrison, 1999). *Erpetogomphus molossus* followed in 2013, described from material found in Sonora, Mexico (Bailowitz et al., 2013). Most recently, *E. oxybelis* was described in 2018, also from specimens in Veracruz (Ortega-Salas, 2018). The only known extinct species in this genus, *E. shii*, was discovered and described from a fossil preserved in Mexican amber, dated to the early Miocene (Zheng et al., 2019).

Little is known about molecular species-level relationships and evolutionary history within *Erpetogomphus*, and to date no molecular phylogeny has been reconstructed beyond the DNA barcoding of a few species representatives for family level analysis (Ware et al., 2017). This lack of data may stem from the rarity of many tropical species, which are seldom observed and are underrepresented in collections (Garrison, 1994).

Our study aims to address this gap by using Anchored Hybrid Enrichment (AHE) data generated from 15 available museum specimens to construct both species and gene trees to better understand phylogenetic relationships and evolutionary history within the genus.

To complement this molecular analysis, we imaged the secondary male genitalia of 15 species using scanning electron microscopy. Together, these approaches provide the most comprehensive phylogenetic analysis of *Erpetogomphus* to date and contribute to a broader effort to resolve relationships within Gomphidae.

## Materials and Methods

### Taxon Sampling

Specimens for 15 *Erpetogomphus* species and 6 outgroup species were sourced from the collections of the American Museum of Natural History (AMNH), the Florida State Collection of Arthropods (FSCA) and the Naturalis Biodiversity Center (Rijksmuseum van Natuurlijke Historie, RMNH) (Table 1). Our analysis does not include the full breadth of *Erpetogomphus* (24 species) due to lack of available material. *Nihonogomphus semanticus*, *N. thomassoni*, *N. viridis, Ophiogomphus cecilia, O. reductus,* and *O. spinicornis* were selected as outgroups because they were found to be the most closely related genera (Newton et al., 2026; Onsongo et al., in prep).

**Table 1:** List of species included in the analysis with associated specimen data including collection source, specimen accession number, and molecular and morphological data availability.

| **Taxa** | **Museum Collection** | **Extract ID** | **Molecular Data; Number of Loci Recovered** | **Morphological Secondary Genitalia** |
|---|---|---|---|---|
| ***Erpetogomphus boa***<br>Selys, 1859 | FSCA | GEODE 18360 | Yes; 115 | Yes (Fig. 9) |
| ***Erpetogomphus bothrops***<br>Garrison, 1994 | FSCA | GEODE 18361 | Yes; 119 | Yes (Fig. 8) |
| ***Erpetogomphus compositus***<br>Hagen in Selys, 1858 | FSCA | GEODE 18848 | No | Yes (Fig. 9) |
| ***Erpetogomphus constrictor***<br>Ris, 1918 | FSCA | GEODE 18362 | Yes; 107 | Yes (Fig. 6) |
| ***Erpetogomphus crotalinus***<br>Hagen in Selys, 1858 | FSCA | GEODE 18363 | Yes; 136 | Yes (Fig. 9) |
| ***Erpetogomphus designatus***<br>Hagen in Selys, 1858 | AMNH: JW | GEODE 18364 | Yes; 121 | Yes (Fig. 10) |
| ***Erpetogomphus elaphe***<br>Garrison, 1994 | FSCA | GEODE 18365 | Yes; 63 | Yes (Fig. 8) |
| ***Erpetogomphus elaps***<br>Selys, 1858 | N/A | GEODE 18366 | Yes; 124 | No |
| ***Erpetogomphus eutainia***<br>Calvert, 1905 | N/A | GEODE 18367 | Yes; 107 | No |
| ***Erpetogomphus heterodon***<br>Garrison, 1994 | FSCA | GEODE 18368 | Yes; 130 | Yes (Fig. 9) |
| ***Erpetogomphus lampropeltis***<br>Kennedy, 1918 | FSCA | GEODE 18369 | Yes; 124 | Yes (Fig. 9) |
| ***Erpetogomphus leptophis***<br>Garrison, 1994 | FSCA | GEODE 18370 | Yes; 114 | Yes (Fig. 7) |
| ***Erpetogomphus liopeltis***<br>Garrison, 1994 | FSCA | GEODE 18371 | Yes; 129 | Yes (Figs. 5, 8) |
| ***Erpetogomphus molossus***<br>Bailowitz, Danforth & Upson, 2013 | N/A | GEODE 18372 | Yes; 135 | No |
| ***Erpetogomphus ophibolus***<br>Calvert, 1905 | FSCA | GEODE 18373 | Yes; 42 | Yes (Fig. 6) |
| ***Erpetogomphus sabaleticus***<br>Williamson, 1918 | FSCA | GEODE 18374 | No | Yes (Fig. 6) |
| ***Erpetogomphus sipedon***<br>Calvert, 1905 | FSCA | GEODE 18375 | Yes; 141 | Yes (Fig. 9) |
| ***Erpetogomphus viperinus***<br>Selys, 1868 | FSCA | GEODE 18377 | No | Yes (Fig. 8) |
| ***Nihonogomphus semanticus***<br>Chao, 1954 | RMNH | RMNH.INS. 508663 | Yes; 150 | No |
| ***Nihonogomphus thomassoni***<br>(Kirby, 1900) | RMNH | RMNH4000479232 | Yes; 90 | No |
| ***Nihonogomphus viridis***<br>Oguma, 1926 | FSCA | GEODE 18415 | Yes; 106 | No |
| ***Ophiogomphus cecilia***<br>(Geoffroy in Fourcroy, 1785) | RMNH | RMNH.INS.507519 | Yes; 149 | No |
| ***Ophiogomphus reductus***<br>Calvert, 1898 | FSCA | GEODE 13512 | Yes; 145 | No |
| ***Ophiogomphus spinicornus***<br>Selys, 1878 | FSCA | GEODE 18441 | Yes; 143 | No |

### DNA Extraction and Anchored Hybrid Enrichment Sequencing

One to two legs were removed from each specimen for DNA extraction with Zymo DNA miniprep kits (Irvine, CA). The manufacturer’s standard DNA extraction protocol was slightly modified in the following ways: specimens were incubated for one week, and 100µL of DNA Elution Buffer was added after incubation. Extracted DNA was sent to LGC RAPiD Genomics (Gainesville, Florida, USA) for library preparation, target enrichment, and sequencing following the Anchored Hybrid Enrichment (AHE) (Lemmon et al. 2012) protocol developed for Odonata (Bybee et al., 2021; Goodman et al., 2023; Onsongo et al., 2026). The original AHE probe design was based on 941 conserved exons shared across insects, identified using transcriptomic resources from 24 odonate species (Futahashi et al., 2015; Suvorov et al., 2017) and two assembled odonate genomes (Bybee et al., 2021). For the 15 *Erpetogomphus* specimens included in this study, target enrichment was performed using the GEODE 20 kb AHE probe set targeting 92 loci, and the resulting libraries were sequenced on an Illumina HiSeq 2500 platform.

### Anchored Hybrid Enrichment Pipeline

As in Goodman et al. (2023), Tolman et al. (2024), Onsongo et al. (2026), and other GEODE projects, we used a modified AHE pipeline from Goodman et al. (2023) that was based on Breinholt et al. (2018). Sequence data were processed and analyzed on the MENDEL HPC at the American Museum of Natural History. We processed raw reads for quality control (i.e., we filtered and trimmed adapters from our reads) with fastp v0.23.2 (Chen et al., 2018; Chen, 2023) and produced a summary quality report that we visualized with MultiQC v1.13 (Ewels et al., 2016). Our pipeline employed an iterative baited assembly approach to recover and assemble quality-filtered reads for individual AHE loci. Although target enrichment was performed using the reduced 20 kb probe set targeting 92 loci, bioinformatic sequence recovery employed the full reference target set comprising 1,306 loci (500 kb), using the chromosome-level genome assembly of the petalurid *Tanypteryx hageni*, generated using PacBio HiFi long-read sequencing and Hi-C scaffolding (Tolman et al., 2023). This reference genome was selected based on its high assembly completeness and the close phylogenetic relationship between Petaluridae and Gomphidae. The use of the broader reference target set facilitated the recovery of homologous sequences beyond the original enrichment targets. Following sequence assembly, orthology assessment, alignment, trimming, and filtering, 152 loci represented by at least four taxa were retained for downstream phylogenetic analyses. Of these, 90 corresponded to the original 20 kb AHE reference set, whereas 62 corresponded to additional loci represented in the broader reference dataset.

Sequence assembly was performed using SPAdes v3.15.4 (Prjibelski et al., 2020). Orthologous sequences were subsequently identified using the UBLAST algorithm implemented in USEARCH v11.0.667 (Edgar, 2010). To minimize the inclusion of paralogous sequences, loci with multiple hits across the reference genome were excluded, and a single homologous sequence per locus per sample was retained based on the best reciprocal hit between the query and reference sequences.

Individual loci were aligned using the L-INS-i algorithm implemented in MAFFT v7.526 (Katoh & Standley, 2013) and trimmed using the automated heuristic method implemented in trimAl v1.4.1 (Capella-Gutiérrez et al., 2009). The resulting alignments were concatenated into a supermatrix using FASconCAT v1.11 (Kück & Meusemann, 2010) for phylogenetic inference.

### Phylogenetic Analysis

#### Maximum Likelihood

Phylogenetic relationships were reconstructed using maximum likelihood (ML) in IQ-TREE 2 (Minh et al., 2020b), employing a partitioned analysis to account for variation in evolutionary rates and nucleotide substitution patterns among loci. The optimal partitioning scheme and best-fitting substitution models were selected using ModelFinder (Kalyaanamoorthy et al., 2017), resulting in 14 partitions with models including GTR+F+G4 and GTR+F+I+G4 (Supplementary File S1). Node support was assessed using 1,000 ultrafast bootstrap (UFBoot2) replicates (Hoang et al., 2018) and the Shimodaira–Hasegawa approximate likelihood ratio test (SH-aLRT; Guindon et al., 2010).

Individual gene trees were reconstructed for all 152 loci using IQ-TREE 2, with the best-fitting substitution model for each locus selected using ModelFinder. Branch support was evaluated using 1,000 ultrafast bootstrap replicates, with nearest-neighbor interchange refinement (-bnni) applied to reduce potential overestimation of bootstrap support. The resulting gene trees were used to infer a species tree under the multispecies coalescent framework using ASTRAL-III v5.7.8 (Zhang et al., 2018), with branch support assessed using local posterior probabilities.

#### Gene and Site Concordance Factors

Gene concordance factors (gCFs) and site concordance factors (sCFs) were calculated using IQ-TREE 2 to evaluate phylogenetic discordance (Minh et al., 2020a). The concatenated ML phylogeny served as the reference tree, with gCFs estimated from 152 individual gene trees and sCFs calculated by sampling 100 quartets per internal branch. Gene discordance factors (gDF1, gDF2, and gDFP) were also estimated to quantify support for alternative relationships. Concordance values were examined alongside bootstrap and SH-aLRT support to assess the consistency of phylogenetic relationships across loci and nucleotide sites.

#### Divergence Time Estimation

Divergence times were estimated in BEAST X v10.5.1 (Baele et al., 2025b) on the AMNH computing cluster from the concatenated alignment. Topology was estimated, with *Erpetogomphus* and *Erpetogomphus + Nihonogomphus* both constrained to be monophyletic. The only fossil known from the genus is *Erpetogomphus shii* Zheng et al., 2019, a complete female preserved in Chiapas amber from Simojovel de Allende, Mexico (La Quinta Formation; holotype RX001). *Erpetogomphus shii* was assigned to the genus on wing venation, head and female genital characters, whereas extant species are diagnosed mainly by male genitalia, so its position relative to the living species cannot be determined without further morphological assessment of extant species female genitalia. We therefore used it to calibrate the stem of *Erpetogomphus* (the *Erpetogomphus–Nihonogomphus* divergence) rather than the crown. Published age estimates for Chiapas amber range from the earliest Miocene, with deposition beginning at 22.8 Ma (Perrilliat et al., 2010), to the middle Miocene at 15 Ma (Riquelme et al., 2014, 2015). We therefore used 15 Ma, the youngest published estimate, as a conservative minimum age. The root (the divergence between *Ophiogomphus* and *Erpetogomphus + Nihonogomphus*) was given a broad uniform prior of 15–319.9 Ma. The upper bound is the maximum applied to all odonate calibrations by Newton et al. (2026), and no secondary calibrations were used. We ran the analysis for 50 million generations, sampling every 5,000 generations, with an uncorrelated lognormal relaxed clock, unpartitioned. We discarded the first 15 million generations (30%) as burn-in because the chain reached a second plateau based on visualization of runs in Tracer v1.7.2 (Rambaut et al., 2018), while also checking for ESS values over 200. The 7,001 trees remaining after the burn-in were summarized as a highest independent posterior subtree reconstruction (HIPSTR) tree in TreeAnnotator v10.5.0 (Baele et al., 2025a).

#### Morphological Analysis: Scanning Electron Microscopy

Penes were dissected from the 15 available male specimens (Table 1) with forceps and micro-scissors. Penes were placed on aluminum stubs and sputter-coated in a gold-palladium mixture. Each penes was imaged under a Hitachi S-4700 FE-SEM at the American Museum of Natural History. Images were taken from both dorsal and lateral angles (Figs. 5–10). We examined the first, second, third, and fourth segments of the penes and closely assessed specific traits for comparison based on their molecular phylogenetic relationships. These traits included the cornua, prepuce, and lateral lobes on segment 4, and the saddle on segment 1 (Gamett & Onsongo et al., in prep).

Some of the *Erpetogomphus* species were not imaged but were included in molecular analyses because we lacked suitable male specimens. These taxa were *E. elaps, E. eutainia* and *E. molossus*. For those species, where possible, we consulted the literature and original species descriptions to determine their morphological features.

## Results

### Data Recovery: AHE Data Collection and Phylogenetic Analysis

A total of 152 Anchored Hybrid Enrichment (AHE) loci were recovered and used for phylogenetic analysis, representing 21 specimens across three genera of Gomphidae, including 15 species of the *Erpetogomphus* ingroup, three species of *Nihonogomphus*, and three species of *Ophiogomphus* as outgroups. The final concatenated alignment comprised 90,376 nucleotide sites across 21 taxa, with approximately 26.37% ambiguous nucleotide data. Of these, 13,283 were parsimony-informative sites, 12,398 were singleton sites, and 64,695 were constant sites. Locus recovery per specimen ranged from 42 to 150 loci (27.63–98.68%; Table S2), with an average recovery of approximately 77.05%. The highest locus recovery was in *Nihonogomphus semanticus* (150 loci), followed by *Ophiogomphus cecilia* (149 loci), whereas *E. ophibolus* (42 loci) and *E. elaphe* (63 loci) exhibited the lowest recovery. All 152 loci were used for individual gene tree reconstruction and subsequent species-tree inference using ASTRAL.

### Phylogenetic Relationships

#### Concatenated Tree

Both the concatenated Maximum Likelihood (ML) tree (Fig. 2) and coalescent species tree (ASTRAL) (Fig. 3) recovered *Erpetogomphus* as monophyletic with three strongly supported evolutionary clades: Clade 1 consists of *E. constrictor* and *E. ophibolus*; Clade 2 comprises *E. eutainia* and *E. leptophis*; Clade 3 contains (*E. bothrops, E. liopeltis, E. elaphe, E. elaps*) and (*E. designatus, E. boa, E. molossus, E. heterodon, E. crotalinus, E. lampropeltis,* and *E. sipedon*).

**Figure 2.**
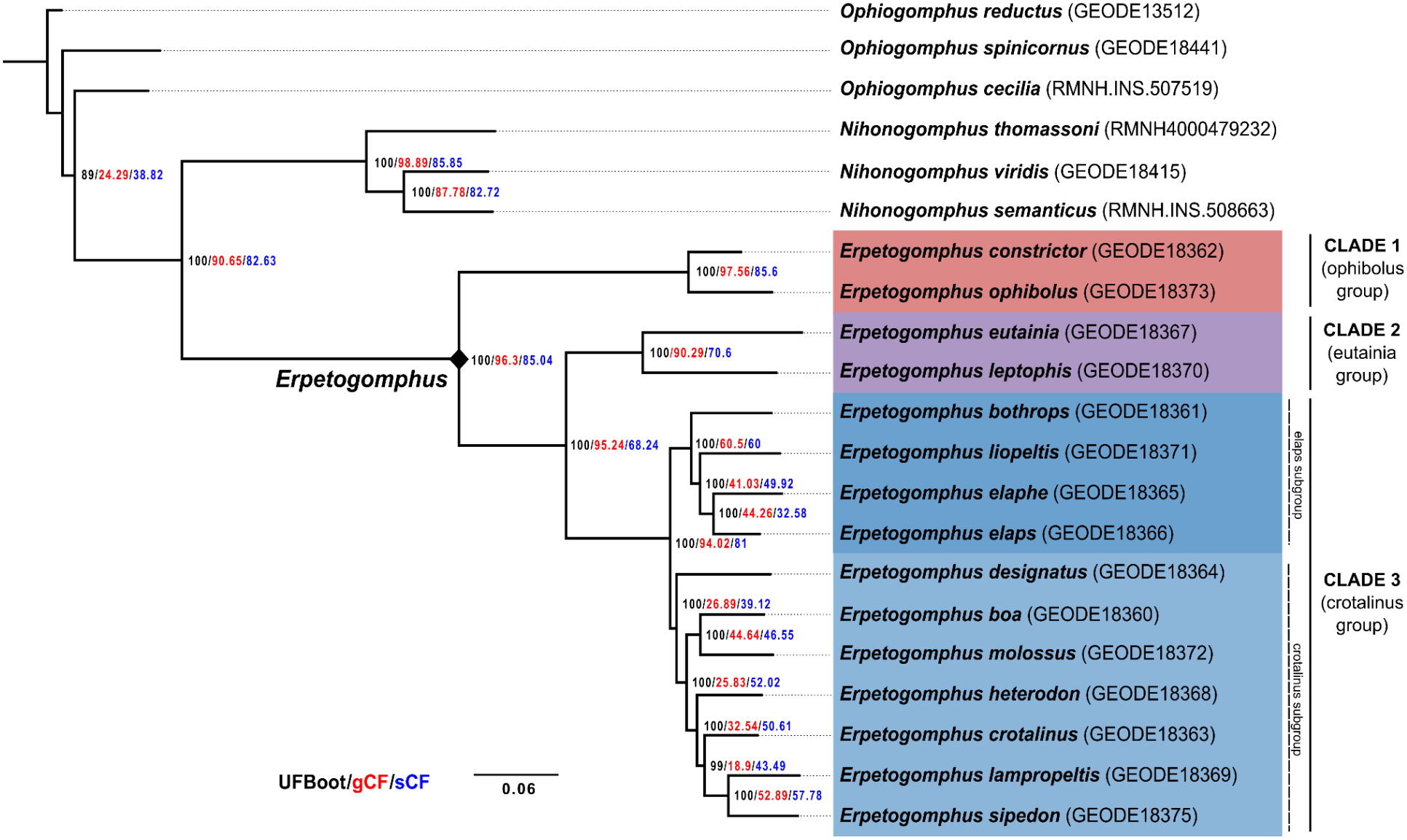
Maximum likelihood species phylogram generated from the concatenated AHE alignment. Bootstraps shown in black above branches, followed by gene concordance factor in red and site concordance factor in blue. Scale bar indicates substitutions. Clade 1 (red) includes *E. constrictor* and *E. ophibolus*; Clade 2 (purple) comprises *E. eutainia* and *E. leptophis*; and Clade 3 (blue) contains the remaining 11 species, forming two subclades indicated by dashed brackets: *E. bothrops*, *E. liopeltis*, *E. elaps*, and *E. elaphe* (dark blue) and *E. designatus*, *E. boa*, *E. molossus*, *E. crotalinus*, *E. heterodon*, *E. sipedon*, and *E. lampropeltis* (light blue).

**Figure 3.**
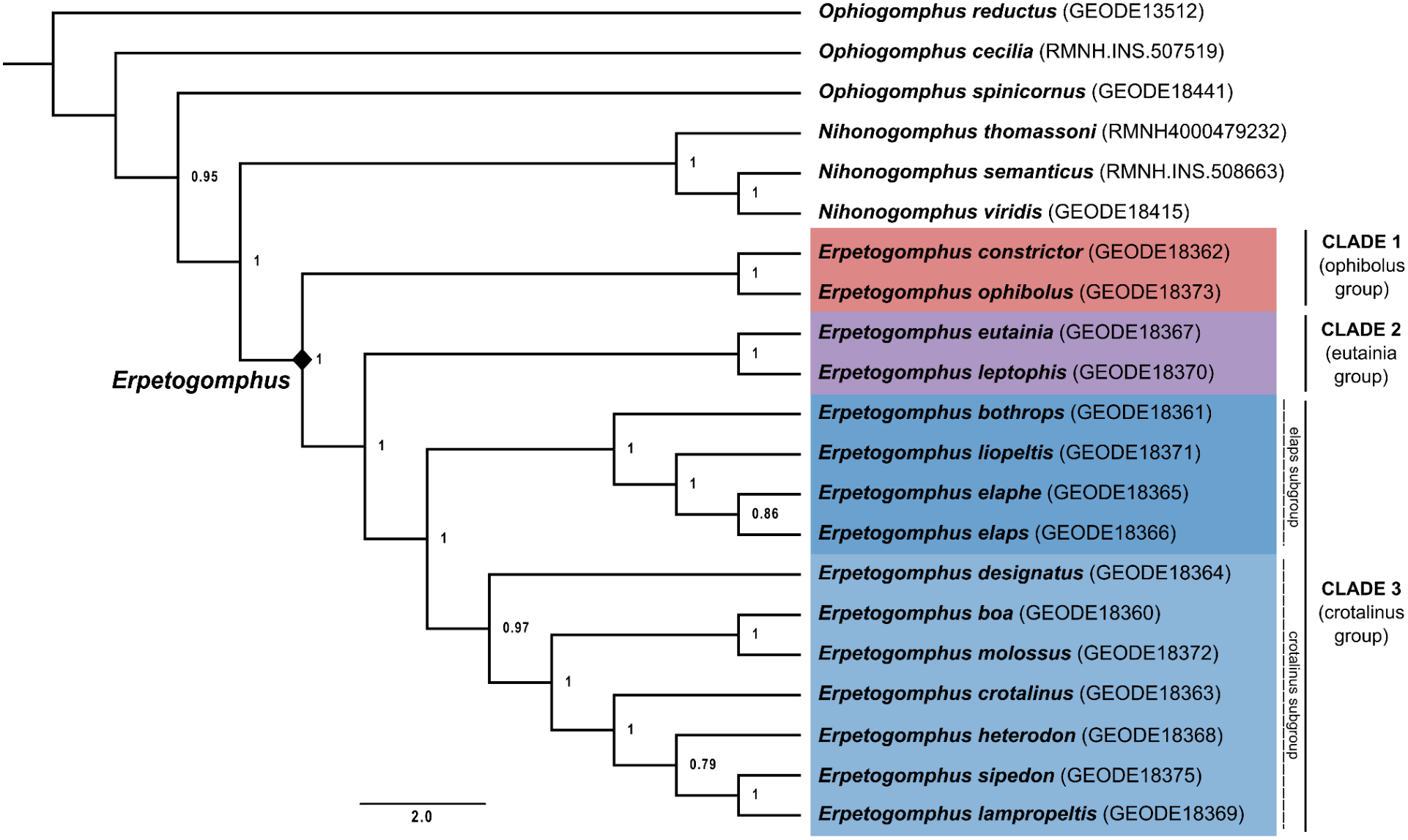
Coalescent species tree of *Erpetogomphus* inferred using ASTRAL-III from 152 individual gene trees generated from Anchored Hybrid Enrichment (AHE) data. The phylogeny recovered *Erpetogomphus* with three major evolutionary clades. Clade 1 (red) includes *E. constrictor* and *E. ophibolus*; Clade 2 (purple) comprises *E. eutainia* and *E. leptophis*; and Clade 3 (blue) contains the remaining 11 species, forming two subclades indicated by dashed brackets: *E. bothrops, E. liopeltis, E. elaps,* and *E. elaphe* (dark blue) and *E. designatus, E. boa, E. molossus, E. crotalinus, E. heterodon, E. sipedon, and E. lampropeltis* (light blue). Node values indicate ASTRAL local posterior probabilities, with values approaching 1.0 indicating strong support. Branch lengths are expressed in coalescent units.

#### ASTRAL Tree

Our ASTRAL tree (Fig. 3) was largely congruent with our concatenated tree. *Erpetogomphus designatus* was resolved as the earliest diverging lineage within the crotalinus subgroup in the concatenated tree and in the ASTRAL tree.

#### Gene Tree Concordance

The concatenated and coalescent trees are largely congruent except for *E. heterodon*, which swaps places with *E. crotalinus* as sister to (*E. lampropeltis* + *E. sipedon*). This part of the tree also shows the most gene tree discordance. Concordance was high for the deeper nodes, including crown *Erpetogomphus* (gCF 96.3, sCF 85.0), the ophibolus (gCF 97.6, sCF 85.6), eutainia (gCF 90.3, sCF 70.6) and crotalinus groups (gCF 94.0, sCF 81.0), and the eutainia + crotalinus clade (gCF 95.2, sCF 68.2). Within the crotalinus group, however, concordance dropped sharply despite near 100% bootstrap support. gCF was 60.5 for the elaps subgroup and 18.9–52.9 within the crotalinus subgroup. The lowest values were at the *E. crotalinus* + (*E. lampropeltis + E. sipedon*) clade (gCF 18.9, sCF 43.5), the node at which the two trees disagree, and at the node uniting *E. designatus* with the rest of the crotalinus subgroup (gCF 26.9, sCF 39.1).

#### Divergence Time Estimation

Node ages are reported as means with 95% HPD intervals (Fig. 4). The divergence between *Ophiogomphus* and *Erpetogomphus + Nihonogomphus* was estimated at 20.4 Ma and the split between *Erpetogomphus* and *Nihonogomphus* at 19.8 Ma, both in the early Miocene. Crown *Erpetogomphus* dates to 12.5 Ma, near the Middle–Late Miocene boundary. The ophibolus group diverged from the remaining species at the crown node, and the eutainia and crotalinus groups separated at 8.6 Ma. Crown ages of the major groups all fall in the latest Miocene to Pliocene: The crotalinus group at 5.3 Ma, the eutainia group at 5.3 Ma, the *E. designatus + crotalinus* subgroup at 4.9 Ma, the crotalinus subgroup excluding *E. designatus* at 4.1 Ma, the elaps subgroup at 4.0 Ma, and the ophibolus group at 3.4 Ma. The youngest divergences, between sister species within the crotalinus subgroup, date to approximately 2.6 Ma, near the Pliocene–Pleistocene boundary.

**Figure 4.**
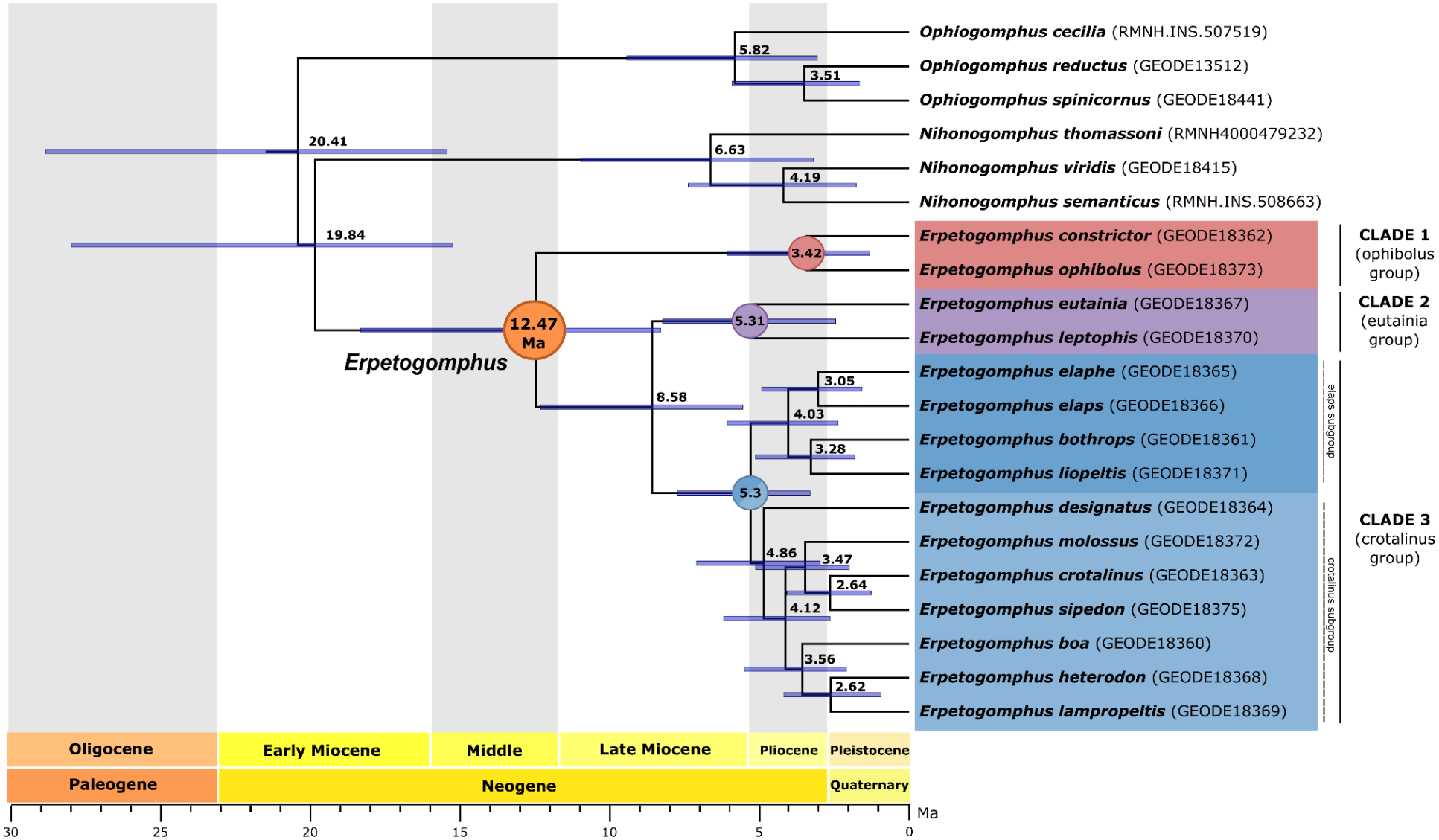
Time-calibrated phylogeny of *Erpetogomphus* estimated in BEAST X v10.5.1 from the concatenated AHE alignment. Node labels give mean ages in millions of years (Ma), and blue bars show 95% highest posterior density (HPD) intervals. The *Erpetogomphus + Nihonogomphus* node was calibrated with a minimum age of 15 Ma based on the Chiapas amber fossil *E. shii*. The orange circle marks crown *Erpetogomphus*, and colored circles mark the crowns of the ophibolus (red), eutainia (purple) and crotalinus (blue) groups. Geological epochs and periods are shown above the time axis.

#### Morphology: Genitalia SEMs

Scanning electron micrographs of the penes (Figs. 5–10) showed that most of the variation among species sits on segment 4, which carries the lateral lobe, cornua, hood and prepuce, but also that the saddle projection on segment 1 exhibits significant variability between species and groups. The ophibolus group has a well developed prepuce, tiny lateral lobes and cornua that are reduced or absent (Fig. 6: *E. constrictor, E. ophibolus, E. sabaleticus*). *Erpetogomphus leptophis*, the single eutainia group species we imaged, has a different arrangement; its frill-like lateral lobes hide a reduced prepuce, its cornua are long and pointed, and a pair of blunt sclerotized tubercles sit on top of segment 3 (Fig. 7).

**Figure 5.**
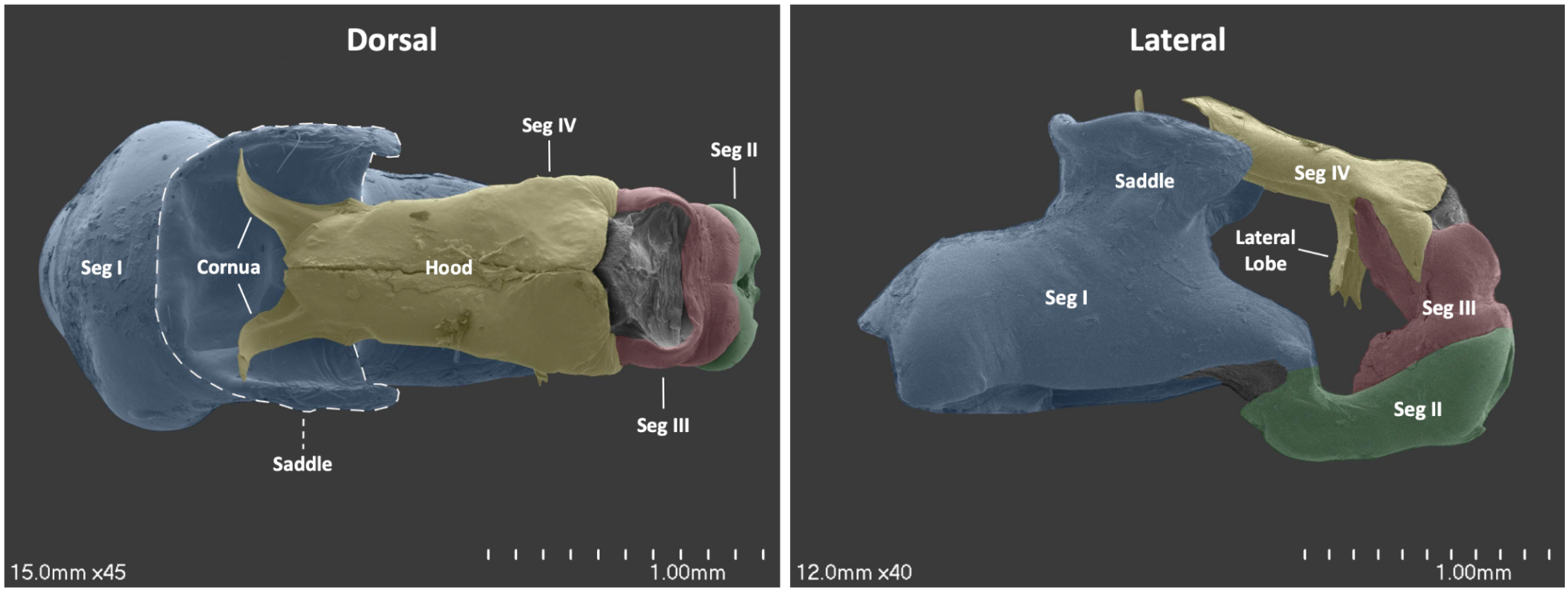
Labeled dorsal and lateral SEM micrographs (*E. liopeltis*) depicting penes segments and diagnostic features.

**Figure 6.**
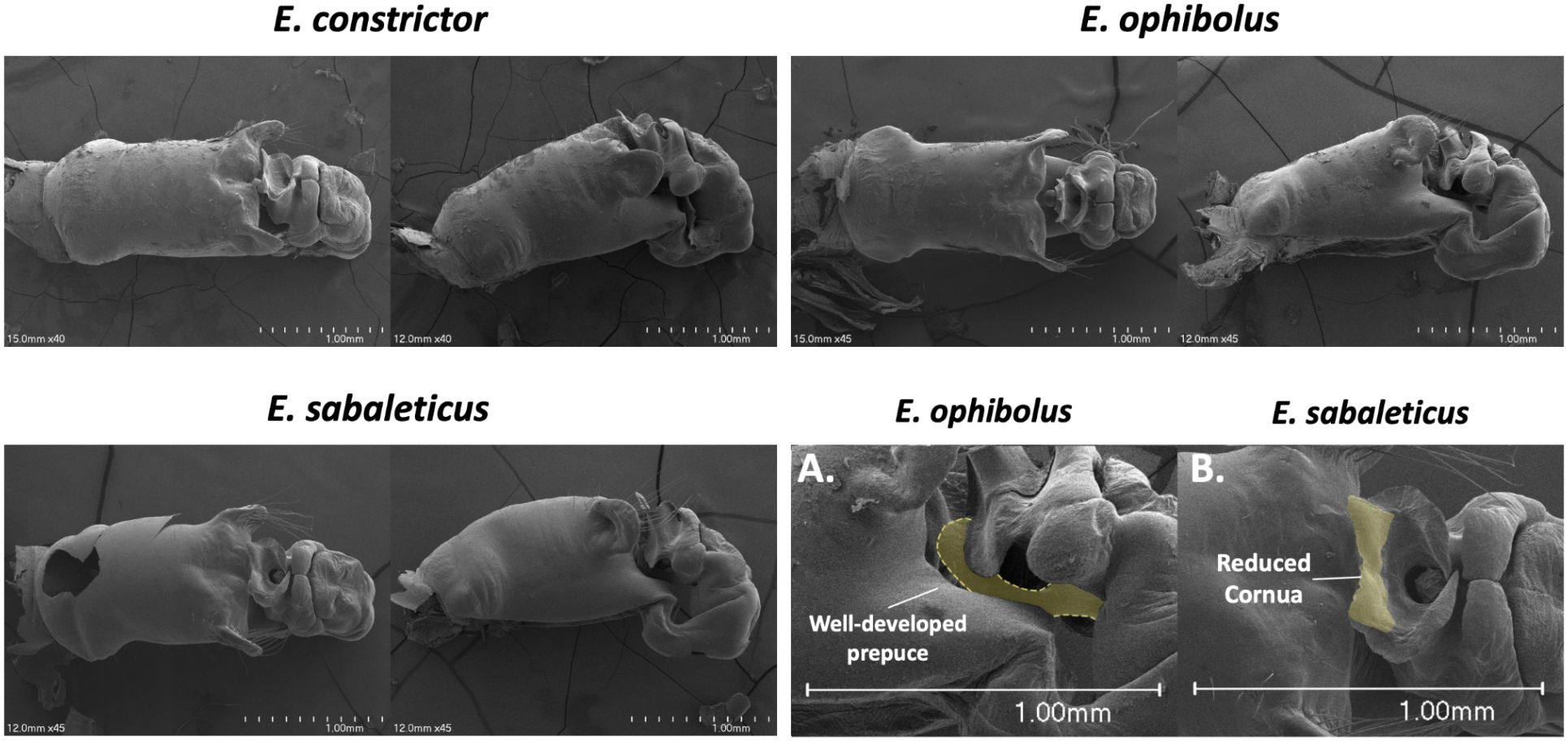
Dorsal and lateral scanning electron micrographs of *Erpetogomphus* spp. penes within the ophibolus group. In the same images, zoomed in, key features are labeled in yellow (A, B). The ophibolus group is defined by a well-developed prepuce (A), tiny lateral lobes and a short, bilobed saddle. Some species in the ophibolus group have reduced or absent cornua (B).

**Figure 7.**
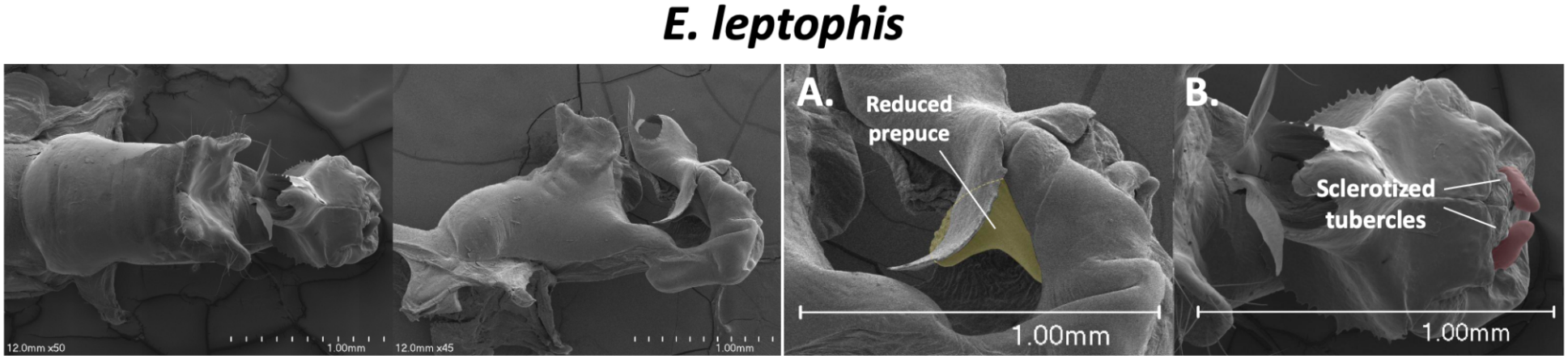
Dorsal and lateral scanning electron micrographs of *E. leptophis* penes. In the same images, zoomed in, key features are labeled in yellow (A) and red (B). The eutainia group is united by frill-like lateral lobes that hide a reduced prepuce (A), with long, pointed cornua and a pair of blunt sclerotized tubercles on top of segment 3 (B).

**Figure 8.**
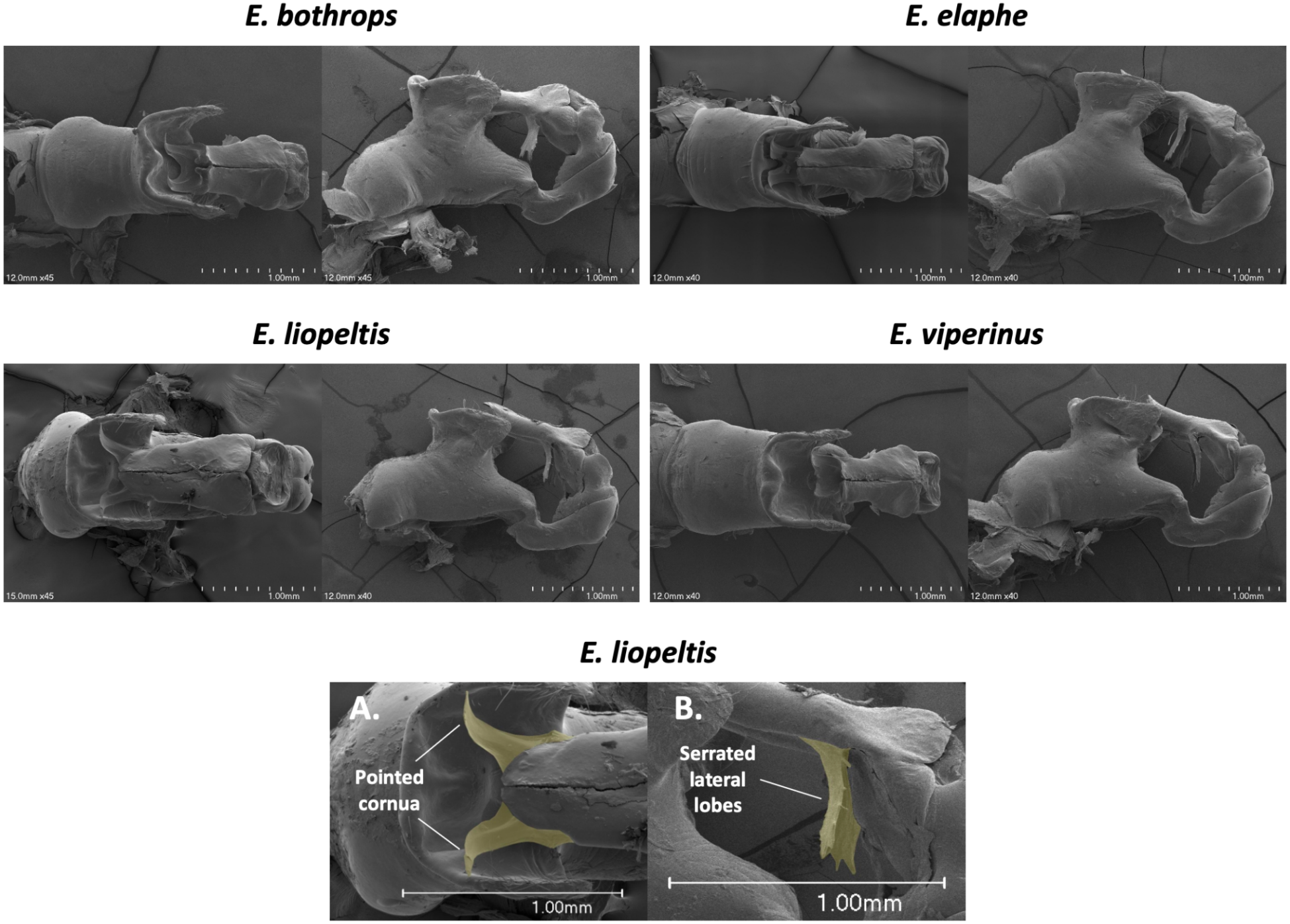
Dorsal and lateral scanning electron micrographs of *Erpetogomphus* spp. penes within the elaps subgroup. In the same images, zoomed in, key features are labeled in yellow (A, B). The broader crotalinus group is united by the absence of a prepuce and the elaps subgroup is united by pointed cornua (A) and knife-like and serrated lateral lobes (B).

**Figure 9.**
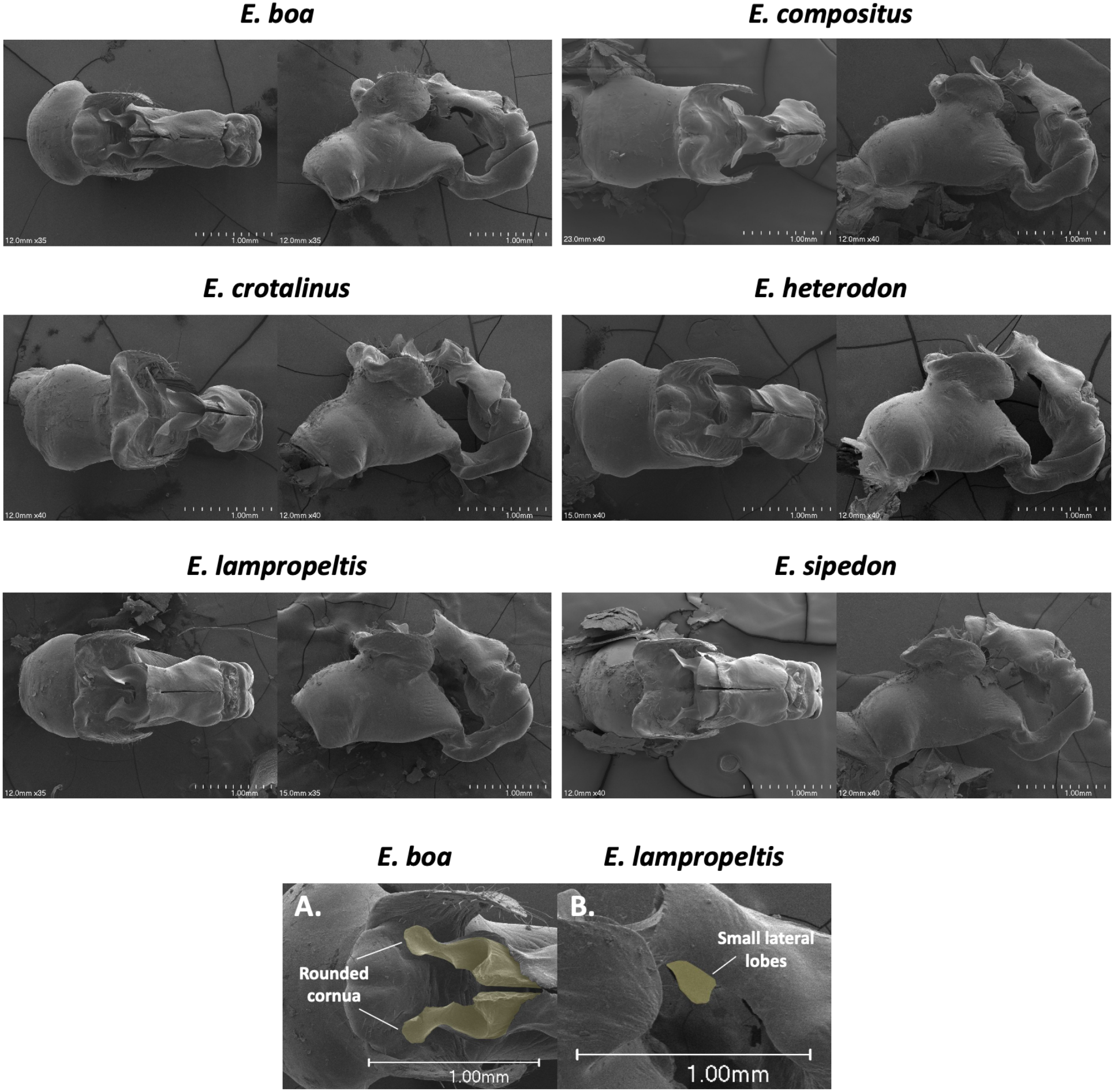
Dorsal and lateral scanning electron micrographs of *Erpetogomphus* spp. penes within the crotalinus subgroup, excluding *E. designatus*. In the same images, zoomed in, key features are labeled in yellow (A, B). The broader crotalinus group is united by the absence of a prepuce and the crotalinus subgroup, excluding *E. designatus,* is united by rounded cornua (A) and a small, semicircular lateral lobe (B).

**Figure 10.**
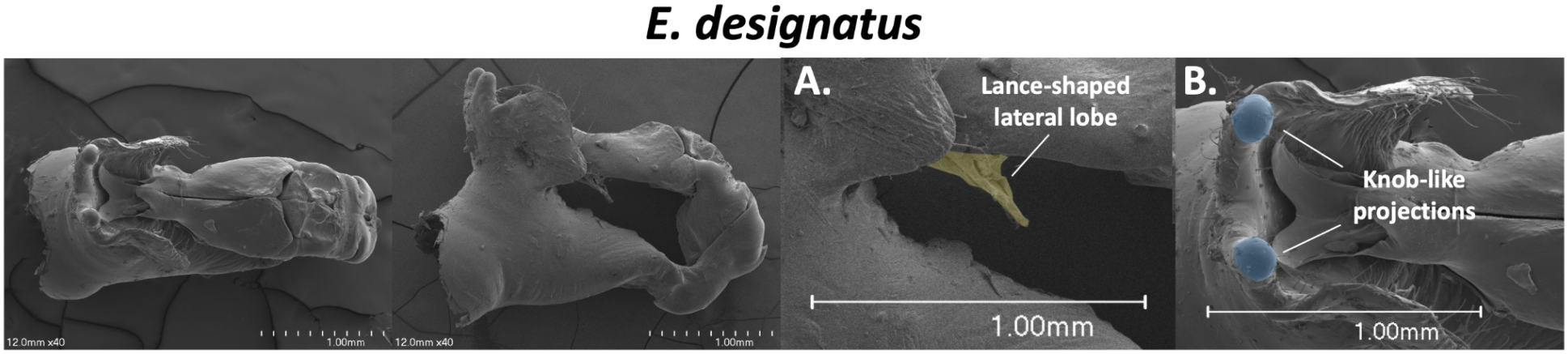
Dorsal and lateral scanning electron micrographs of *Erpetogomphus designatus* penes. *E. designatus* shares penes characteristics from both crotalinus subgroups, including the linear condition of lateral lobe and pointed cornua seen in elaps subgroup species, and widely separated cornua lacking a medial lobe, seen in some of the crotalinus subgroup (*E. heterodon* and *E. compositus*). In the same images, zoomed in, key features are labeled in yellow (A) and blue (B). However, *E. designatus* has unique lance-shaped lateral lobes (A) and a saddle that extends much farther past segment 1, with two knob-like projections (B).

The crotalinus group has no prepuce at all. Within it, the elaps subgroup (*E. bothrops, E. elaphe, E. liopeltis, E. viperinus*) has pointed cornua and knife-like, serrated lateral lobes (Fig. 8). The crotalinus subgroup, excluding *E. designatus* (*E. boa, E. compositus, E. crotalinus, E. heterodon, E. lampropeltis, E. sipedon*), has a small, semicircular lateral lobe instead (Fig. 9). *Erpetogomphus designatus* sits between the two subgroups. It has the linear lateral lobe and pointed cornua of the elaps subgroup. Its lateral lobe is lance-shaped, however, and its segment 1 saddle reaches much farther forward than in any other species, ending in two knob-like projections (Fig. 10).

## Discussion

### Phylogenetic Relationships and Discordance

Both concatenated maximum likelihood and coalescent-based (ASTRAL) analyses of our anchored hybrid enrichment dataset recover the same three major clades identified by Garrison (1994) in his morphological cladogram (i.e., the ophibolus, eutainia and crotalinus groups), thereby providing strong molecular corroboration for his classification. Both subgroups of the crotalinus group (elaps and crotalinus subgroups *sensu* Garrison) are recovered as monophyletic. Notably, *E. molossus* (Bailowitz et al., 2013), described after Garrison’s revision and therefore absent from his analysis, falls within the crotalinus subgroup in every tree we recovered. Species were recovered in similar locations among our reconstructions, but *E. heterodon* varied in its position between our ASTRAL and concatenated tree; both *E. heterodon* and *E. crotalinus* comprised over ∼130 loci, so missing data do not explain this phenomenon.

### Evolution of Secondary Genitalia

Mapping male secondary genitalic characters onto our molecular phylogeny (Fig. 11) shows that each of Garrison’s (1994) three groups is defined by at least one penes character, as are the elaps subgroup and the crotalinus subgroup excluding *E. designatus*. The groups recovered from our molecular data are therefore also diagnosable from morphology. These characters do not all vary at the same depth in the tree, however. Changes in the prepuce and cornua mark the deepest splits, while the shape of the lateral lobe separates the shallower clades.

**Figure 11.**
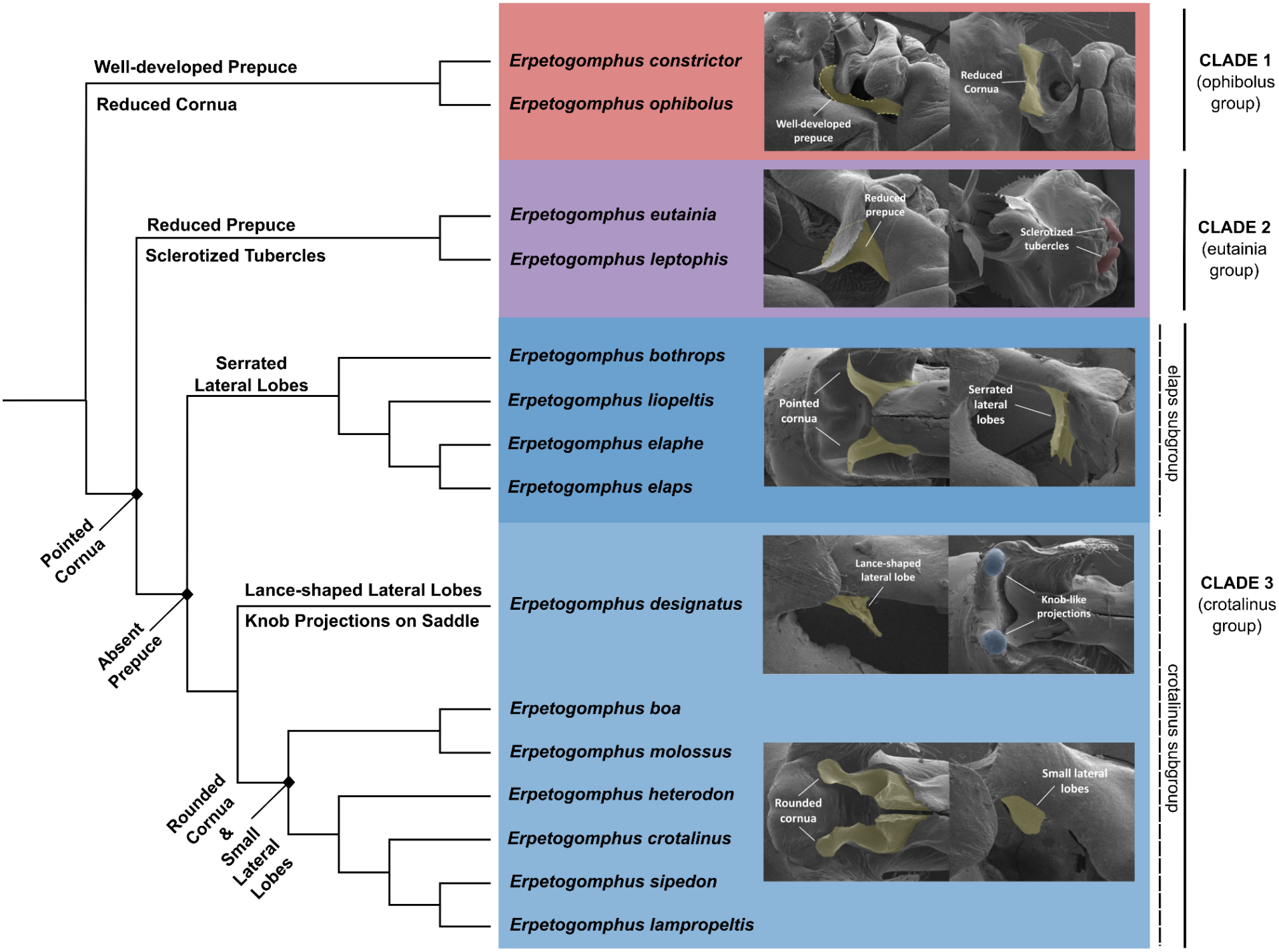
Simplified phylogeny of *Erpetogomphus* with male secondary genitalic characters mapped onto branches and nodes. Topology follows the concatenated maximum likelihood tree (Fig. 2). Outgroups are omitted and branch lengths are not to scale. Characters written along a branch are synapomorphies of the clade it leads to, and characters at marked nodes are shared by all descendants of that node, except where changed further up the tree. Representative SEM micrographs show the diagnostic segment 4 structures highlighted in yellow, segment 3 structures in red and segment 1 structures in blue. Character states for *E. elaps, E. eutainia* and *E. molossus*, which were not imaged, are taken from the literature.

The prepuce shows a nested pattern along the backbone of the tree: it is well-developed in the ophibolus group, reduced in the eutainia group and absent in the crotalinus group. Read in that order, this suggests a stepwise reduction and then loss of prepuce. Because the ophibolus group is sister to all other *Erpetogomphus*, however, the tree alone cannot show whether a well-developed prepuce is ancestral for the genus or derived within the ophibolus group.

The cornua changed in two directions. Pointed cornua unite the eutainia and crotalinus groups. The cornua were reduced or lost in the ophibolus group, a change Garrison (1994) treated as derived, and became rounded in the crotalinus subgroup excluding *E. designatus*.

The lateral lobe is the most variable structure we examined. It takes a different form in almost every clade: tiny in the ophibolus group, frill-like in the eutainia group, serrated in the elaps subgroup, lance-shaped in *E. designatus*, and small and semicircular in the rest of the crotalinus subgroup. Its shape is therefore the most useful single character for telling the shallower clades apart. Two other structures are each restricted to a single lineage and lie outside segment 4, where most variation is concentrated: the sclerotized tubercles on segment 3 in the eutainia group and the knob-like projections on the segment 1 saddle of *E. designatus*.

### Placement of Unsampled Species: Species Relationship Estimations

Five *Erpetogomphus* species are absent from our phylogeny due to a lack of available material: *E. schausi, E. agkistrodon, E. erici, E. oxybelis* and *E. cophias*. Four more are absent due to low locus recovery: *E. sabaleticus, E. tristani, E. viperinus* and *E. compositus.* We can estimate the placement of each into key clades from our male genitalia SEM micrographs and from the genitalia described by Garrison (1994) and in the original descriptions of *E. erici* (Novelo-Gutiérrez & Garrison, 1999), *E. molossus* (Bailowitz et al., 2013) and *E. oxybelis* (Ortega-Salas, 2018) (Table 2). These estimations should be treated with a degree of uncertainty until they are paired with molecular data as well.

**Table 2:** Species Relationship Estimations for *Erpetogomphus* species not included in AHE tree.

| **Species** | **Group** | **Species Relationships** | **Justification based on Morphology** |
|---|---|---|---|
| ***E. sabaleticus***<br>Williamson, 1918 | ophibolus group (cornua-absent subgroup) | With *E. constrictor* and *E. tristani*, sister to *E. ophibolus* | Cornua vestigial; cornua loss unites Garrison’s clade 1.11 (Garrison, 1994, char. 20). Penis inseparable from *E. tristani*, *E. constrictor* and *E. ophibolus* (Garrison, 1994). Epiproct tips fully recurved, as in *E. constrictor* (Garrison, 1994, char. 29). |
| ***E. tristani***<br>Calvert, 1912 | ophibolus group (cornua-absent subgroup) | With *E. constrictor* and *E. sabaleticus*, sister to *E. ophibolus* | Cornua rudimentary, a membranous plate with a squared margin (Garrison, 1994, Fig. 72); cornua loss unites Garrison’s clade 1.11 (Garrison, 1994, char. 20). Males nearly inseparable from *E. sabaleticus* except by caudal appendages (Garrison, 1994). |
| ***E. schausi***<br>Calvert, 1919 | ophibolus group (cornua-present subgroup) | Sister to *E. erici* | Cornua present with divergent tips, not reduced as in the rest of the group (Garrison, 1994). Differs from *E. erici* only in slight, consistent details of the occiput, cercus and epiproct (Novelo-Gutiérrez & Garrison, 1999). |
| ***E. erici***<br>Novelo-Gutiérrez & Garrison, 1999 | ophibolus group (cornua-present subgroup) | Sister to *E. schausi* | Cornua and prepuce well-developed, lateral lobe spinulose. Closest relative is *E. schausi*, separable only by slight but consistent details (Novelo-Gutiérrez & Garrison, 1999). |
| ***E. agkistrodon***<br>Garrison, 1994 | ophibolus group (cornua-present subgroup) | Sister to *E. schausi* + *E. erici* | Penes like *E. schausi* and *E. erici*: cornua present, prepuce, small semicircular spinulose lateral lobes, plus a decumbent cercus (Novelo-Gutiérrez & Garrison, 1999; Ortega-Salas, 2018). Outgroup position is our hypothesis; Garrison (1994) found no synapomorphy uniting it with *E. schausi*. |
| ***E. oxybelis***<br>Ortega-Salas, 2018 | Ophibolus group (cornua-present subgroup) | Sister to *E. schausi*, *E. erici* and *E. agkistrodon* (alternative: sister to cornua-absent group) | Cornua present and bilobed, prepuce well developed (Ortega-Salas, 2018), which excludes it from Garrison’s clade 1.11 (Garrison, 1994, char. 20). Lateral lobe a small rounded tooth, lacking the spinulose lobe of the other three (Ortega-Salas, 2018). Alternative: bilobed cornua resemble the bilobate vestiges of *E. constrictor* and *E. ophibolus* (Garrison, 1994), and its cercus shares Garrison’s clade 1.11 characters (Ortega-Salas, 2018). |
| ***E. viperinus***<br>Selys, 1868 | crotalinus group, elaps subgroup | Sister to the other elaps subgroup species (alternative: sister to *E. bothrops*) | Garrison's (1994) cladogram places it sister to *E. bothrops*, *E. liopeltis*, *E. elaphe* + *E. elaps* (clade 1.2211). Has the subgroup's knife-like lateral lobe (char. 17) and pointed cornua with a median shoulder (Garrison, 1994). Shares a transverse female postocciput with *E. bothrops* (Garrison, 1994). |
| ***E. compositus***<br>Hagen in Selys, 1858 | crotalinus group, crotalinus subgroup | Sister to *E. heterodon* (alternative: elsewhere in *the heterodon + crotalinus + lampropeltis + sipedon* clade) | Cornua like *E. heterodon*: moderately long, widely separated, tips broadly rounded, no medial lobe (Garrison, 1994, char. 19). Anterior hamule like *E. crotalinus*, *E. sipedon* and *E. lampropeltis* (Garrison, 1994). Garrison's cladogram leaves *E. heterodon*, *E. compositus* and *E. boa* + *E. cophias* unresolved. |
| ***E. cophias***<br>Selys, 1858 | crotalinus group, crotalinus subgroup | Sister to *E. boa,* within the *boa + molossus* clade | Shares three synapomorphies with *E. boa*: anterior hamule, posterior hamule and cornua shape (Garrison, 1994, chars. 10, 11, 19). *E. molossus*, sister to *E. boa* in our tree, shares partly hyaline apical cornual lobes with both (Garrison, pers. comm. in Bailowitz et al., 2013). |

We expect the ophibolus group, which is sister to all other *Erpetogomphus* in our tree, to stay together and remain basal and to include *E. sabaleticus*, *E. tristani*, *E. schausi, E. erici, E. oxybelis* and *E. agkistrodon*. Only *E. constrictor* and *E. ophibolus* are sampled, so our tree says little about the relationships within the group, and we follow Garrison’s (1994) cladogram. In it, *E. sabaleticus* and *E. tristani* join *E. constrictor*, with *E. ophibolus* as its sister (clade 1.11; Garrison, 1994, Fig. 216). The penile cornua are our main guide to placing the remaining species. Garrison (1994) noted that most Gomphidae, including his outgroup *Ophiogomphus severus*, have long, strap-like cornua, and he treated their loss as a synapomorphy of clade 1.11. This matches the reduced or absent cornua we observed in *E. constrictor* and *E. ophibolus*. We therefore expect *E. sabaleticus* and *E. tristani*, which Garrison described as having vestigial and rudimentary cornua respectively, to fit this pattern. By contrast, *E. schausi, E. erici, E. agkistrodon and E. oxybelis* all retain cornua. They are divergent-tipped in *E. schausi* (Garrison, 1994), which Garrison (1994) noted is the one exception to cornual reduction in the group, well-developed in *E. erici* (Novelo-Gutiérrez & Garrison, 1999), and bilobed in *E. oxybelis,* with a triangular posterior lobe about twice the length of a rounded proximal lobe (Ortega-Salas, 2018). Because they have not lost their cornua, we expect these four to fall outside clade 1.11, and we hypothesize that they form a clade sister to it. Retaining cornua is plesiomorphic under Garrison’s description, so this grouping also rests on the small, spinulose, semicircular lateral lobe shared by *E. schausi, E. erici* and *E. agkistrodon* (Novelo-Gutiérrez & Garrison, 1999). *Erpetogomphus erici* and *E. schausi* are the closest pair, separable only by slight but consistent details (Novelo-Gutiérrez & Garrison, 1999). We place *E. agkistrodon*, whose penes resembles both, as the next outgroup. This position is a hypothesis, because Garrison (1994) found no synapomorphy uniting it with *E. schausi*. We place *E. oxybelis* as sister to these three because it lacks their spinulose lobe, and instead has a small rounded tooth like the tiny lobes of clade 1.11 (Ortega-Salas, 2018). Its bilobed cornua also resemble the bilobate vestiges Garrison (1994) described in *E. constrictor* and *E. ophibolus*, so they may represent a stage before cornua loss. If so, *E. oxybelis* could instead be sister to clade 1.11, which would make the cornua-bearing species a grade rather than a clade. Cornua alone cannot separate these hypotheses and the cercus characters in the original description point toward clade 1.11, so sequence data from *E. oxybelis* are needed to resolve its placement.

Within the crotalinus group, the elaps subgroup lacks only *E. viperinus*. Its penes most resembles *E. bothrops*, so we predict it falls near *E. bothrops* or at the base of the subgroup. In the crotalinus subgroup, we expect *E. cophias* to join *E. boa* and *E. molossus*, most likely as sister to *E. boa*. Garrison (1994) treated *E. boa* and *E. cophias* as a well-supported pair, and all three share translucent, expanded cornual tips (Bailowitz et al., 2013). We expect *E. compositus* to fall sister to *E. heterodon*, since their penes are essentially identical and Garrison (1994) separated them only on head characters.

These placements are least certain where our own tree lacks certainty. Bootstrap support is near 100 across the tree, but gene concordance is low (gCF 18.9–26.9) at the *E. designatus* node and in the *E. crotalinus* + (*E. lampropeltis, E. sipedon*) clade. This points to gene tree discordance, so any species whose predicted position lies near those nodes, including *E. compositus*, should be treated cautiously until their own AHE data are available. Sequencing *E. oxybelis* and *E. cophias* would be the most informative next step to help resolve contentious relationships in the ophibolus and crotalinus groups.

### Timing of Erpetogomphus Diversification

Our dated phylogeny places the split between *Erpetogomphus* and *Nihonogomphus* in the early Miocene, approximately 19.8 Ma, and the origin of crown *Erpetogomphus* at approximately 12.5 Ma. These ages should be read as minimum estimates. The analysis includes a single fossil calibration with only a minimum age, and the posterior ages of the two oldest nodes remain close to that minimum, so the absolute timescale is set largely by the calibration rather than by the sequence data. However, the relative timing of divergences within the genus is better constrained than the absolute ages. The dates are nonetheless consistent with the fossil record. *Erpetogomphus shii* is at least 15 Ma old and dated to 22.8 Ma by Zheng et al. (2019), older than our estimate for crown *Erpetogomphus*. This supports treating *E. shii* as a member of the stem lineage rather than any living species group, as its diagnosis from wing venation, head and female characters indicates that the lineage existed several million years before the living species began to diverge.

Within the genus, the dated tree shows a long stem branch followed by a compressed period of diversification. The ophibolus group separated first, the eutainia and crotalinus groups had diverged by about 8.6 Ma, and most divergences within groups fall between 5.3 and 2.5 Ma. The genitalic characters that define each group (Figs. 5–11) therefore arose along branches spanning roughly 12.5 to 3.5 Ma, and were in place by the Pliocene, whereas the species-level differences in penes and cornua shape within the crotalinus group accumulated over a few million years at most. The short internal branches of the crotalinus group are consistent with these closely spaced divergences, which leave little time for gene lineages to sort and may explain the low gene concordance factors we recovered there (gCF 18.9–26.9).

### Placement and Divergence of E. designatus

All three of our analyses place *E. designatus* as sister to the rest of the crotalinus subgroup (ML bootstrap 100, ASTRAL LPP 1.0, BEAST PP 1.0), matching Garrison’s (1994) morphological placement exactly. Garrison himself considered this placement open to revision, noting that *E. designatus* “combines characters of the *E. elaps* subgroup… and even apomorphic characters common to the *E. crotalinus* (s.s.) group” (Garrison, 1994, p. 179). Our comparisons of the penes support his observation. As we described previously, *E. designatus* shares a linear lateral lobe and pointed cornua with the elaps subgroup and widely separated cornua with some members of the crotalinus subgroup, but its lance-shaped lateral lobes and its long saddle ending in two knob-like projections occur in no other species (Fig. 10).

Our dated tree offers one explanation for this mix of shared and unique traits. *Erpetogomphus designatus* split from the rest of the crotalinus subgroup about 4.9 Ma, only ∼0.4 million years after the crotalinus and elaps subgroups diverged, and ∼0.7 million years before the remaining crotalinus subgroup species began to diversify. Any genitalic traits *E. designatus* shares with the crotalinus subgroup therefore had to arise within that brief window, which may be why it shares so few derived traits with that subgroup and retains features also seen in the elaps subgroup. The lineage leading to *E. designatus* has evolved independently for nearly 5 million years, making it the oldest single-species lineage in the crotalinus group. Its unique traits may therefore reflect the length of its independent history rather than unusually rapid genitalic evolution. Because *E. designatus* is the only living species on this branch, we cannot tell where along the branch these traits arose, or whether extinct relatives once shared them.

The same short interval makes this placement harder to pin down than its support values suggest. Gene concordance at the *E. designatus* node is low (gCF 26.9; sCF 39.1), as expected when divergences are spaced so closely that gene lineages have little time to sort. Introgression among *E. designatus* and members of the elaps or crotalinus subgroups could produce a similar signal and could also contribute to its mosaic of characters. Sequencing multiple specimens of *E. designatus* and its closest relatives would show whether its position reflects a true early divergence or gene flow between the subgroups.

### Future Directions

Future studies should sequence the nine species missing from our phylogeny, particularly *E. oxybelis* and *E. cophias*, whose placements are the least certain (Table 2), and the members of the ophibolus group whose placements are predicted from morphology alone (*E. sabaleticus* and *E. tristani*). Sampling multiple individuals per species would allow species boundaries to be assessed. Male secondary genitalic differences are substantial for most species, so we expect species boundaries to be strong. However, gene concordance factors are low, the internal branches of the crotalinus group are short, and our dated tree shows that these divergences occurred rapidly over a short period of time, so tests for introgression and incomplete lineage sorting are warranted.

Our divergence times rest on a single minimum-age fossil calibration. Combining our loci with existing AHE data for other Gomphidae would allow additional, deeper fossil calibrations and a test of whether the ages reported here are robust. Finally, the dated tree provides a framework for reconstructing the historical biogeography and habitat evolution of *Erpetogomphus*, and for formally estimating when the genitalic characters that define each group evolved.

## Conclusion

This study represents the most comprehensive phylogenetic reconstruction of *Erpetogomphus* to date, combining anchored hybrid enrichment data for 15 of the 24 species with comparative morphology of the male secondary genitalia. *Erpetogomphus* is monophyletic and comprises three strongly supported clades, the ophibolus, eutainia and crotalinus groups, which correspond to the groups Garrison (1994) recognized from his morphological analysis, each being defined by genitalic synapomorphies. Calibrated with the Miocene amber fossil *E. shii*, our dated phylogeny indicates that the lineage had separated from *Nihonogomphus* by at least the early Miocene and that the extant species diversified largely from the latest Miocene through the Pliocene. Together, these results exemplify the value of combining molecular, morphological and fossil data to resolve both the relationships and the timing of evolution within the genus.

## Supporting information

Erpetogomphus Supplementary materials

## Acknowledgments

This work was supported by the National Science Foundation (NSF) Awards [Abbott: 2002489; Ware: 2002473; Bybee: 2002432; Guralnick: 2002457: Genealogy of Odonata (GEODE): Dispersal and color as drivers of 300 million years of global dragonfly evolution] and the NSF grant 2244182. We would also like to thank Phoebe Fu for assistance with scanning electron microscopy, Asmeret Bekele for coordinating the AMNH’s NSF-funded REU program, and Ruth Salas for her collections-based support. Specimens were obtained from the American Museum of Natural History, the Florida State Collection of Arthropods and the Naturalis Biodiversity Center.

## Dedication

We dedicate this work to the memory of Dr. Rosser W. Garrison, whose pioneering taxonomic and morphological studies of *Erpetogomphus* laid the foundation for our understanding of the genus. His invaluable contributions to odonate systematics, particularly his comprehensive revision of *Erpetogomphus* (Garrison, 1994), continue to inspire and guide our research. We hope that this study honors his scientific legacy by building upon his foundational work through a phylogenomic perspective.

